# Comparing neural and mesenchymal stem cell-derived extracellular vesicles as a cell-free therapy for Alzheimer’s disease

**DOI:** 10.64898/2026.12.15.773975

**Authors:** Jolene Phelps, Farnoosh Kalantarnia, Amanda Orr, Katherine S. Elvira, Stephanie M. Willerth

**Author notes:** Correspondence to J. Phelps: Department of Mechanical Engineering University of Victoria. Equal contributions (Farnoosh Kalantarnia, Amanda Orr).

## Abstract

Stem cell-derived extracellular vesicles (EVs) are being investigated as potential cell-free therapeutics for Alzheimer’s disease (AD). However, studies outlining the differences between EVs from distinct stem cell sources remain limited. This study compared EV-enriched fractions from human induced pluripotent stem cell (hiPSC)-derived mesenchymal stromal cells (MSCs) and neural stem cells (NSCs) generated from the same hiPSC line. EV fractions were characterized by nanoparticle tracking analysis, transmission electron microscopy, multiplex protein analysis, and mass spectrometry. EV fractions from the two sources had similar particle concentrations but differed in total protein content, recovery of EV-associated proteins, and protein composition. Their effects were evaluated in two hiPSC-derived *PSEN2*-mutant AD models: brain endothelial cells exposed to lipopolysaccharide and astrocytes exposed to amyloid-β oligomers. Both modulated selected cellular responses. In brain endothelial cells, both EV fractions increased Occludin expression and reduced membrane damage, while only NSC-EV fractions increased Claudin-5. In astrocytes, both altered Aβ-associated morphological responses, whereas only MSC-EV fractions significantly reduced oxidative nucleic acid damage. These findings demonstrate that parental cell source influences EV characteristics and biological effects, with potentially complementary functions, supporting further evaluation of both sources for AD therapeutic development.

## 1. Introduction

Alzheimer’s disease (AD), the most prevalent cause of dementia, accounts for 50-70% of dementia cases worldwide [1]. An estimated 50 million people currently suffer from dementia, a number projected to triple by 2050 [2]. The associated economic and caregiving burden is substantial, with costs for health care, long term care and hospice estimated at $345 billion in 2023, in addition to unpaid dementia caregiving being valued at $449.5 billion in 2022 [3]. AD is characterized pathologically by the accumulation of amyloid-β (Aβ) plaques and hyperphosphorylated tau (p-tau) neurofibrillary tangles. These changes are accompanied by neuronal dysfunction, reactive astrocytes and microglia, and damage to the blood-brain barrier (BBB), leading to the eventual loss of brain function and cognitive decline [4]. Therapeutic strategies that address these interconnected pathological processes remain an important unmet need.

Several drugs have been approved by the U.S. Food and Drug Administration for AD, including the disease-modifying monoclonal antibodies lecanemab and donanemab, which target the removal of Aβ from the brain. Although both treatments reduce Aβ burden, the associated improvements in cognition and daily function are modest relative to the reduction in amyloid-PET signal [5–7]. Their use is also associated with amyloid-related imaging abnormalities (ARIA), reported in 21.5% of patients receiving lecanemab and 36.8% receiving donanemab during clinical trials, resulting in edema, hemorrhage, and superficial siderosis [6,7]. The incidence of ARIA is higher among individuals carrying the apolipoprotein E *(APOE)* ε4 allele, a genetic variant associated with AD and cardiovascular issues, experienced by 40-50% of *APOE* homozygotes [5]. These limitations highlight the need for therapeutic approaches capable of addressing multiple aspects of AD pathology without significant side effects.

Stem cell-derived extracellular vesicles (EVs) have recently emerged as a potential cell-free therapeutic approach for AD and related neurodegenerative disorders. EVs are nanosized lipid bilayer-enclosed particles released by cells that carry bioactive proteins, lipids, and nucleic acids capable of modifying the molecular and functional responses of recipient cells [8]. Preclinical studies have reported that stem cell-derived EVs can improve neuronal and glial function, reduce Aβ and p-tau accumulation, and modulate neuroinflammation, oxidative stress, and apoptosis [9]. Some EV populations have also demonstrated the capacity to reach the brain following systemic or intranasal administration, suggesting potential for delivery of therapeutic cargo to the central nervous system [10–16]. EVs offer translational advantages associated with their small size, non-replicating nature, and ability to be characterized, stored, and administered as a cell-free product compared to cell-based therapies [17]. Early clinical investigation has also begun, including a phase I/II study of intranasally injected mesenchymal stem cell (MSC)-EVs in individuals with AD, which reported preliminary safety and cognitive findings [18,19].

EVs from MSCs and neural stem cells (NSCs) have both demonstrated beneficial effects in preclinical AD models [10,20–22]. MSCs have been extensively investigated because of their accessibility and established immunomodulatory properties. NSCs have also demonstrated neuroprotective potential, but because of the invasive nature of acquiring them, research in this area has been limited. However, more recently, induced pluripotent stem cell (iPSC)-derived NSCs have emerged as an alternative source, with their EVs demonstrating similar neuroprotective potential to that of primary NSCs [22]. To date, no studies have directly compared EVs from these two cell types in an AD-relevant context. Therefore, there is a need to compare MSC- and NSC-EV populations to determine differences in EV yield, molecular composition, and biological activity that may direct future translational efforts. Using human iPSC (hiPSC)-derived MSCs and NSCs from the same genetic background offers a unique opportunity to compare these properties while minimizing variability associated with differences in donor genotype.

In this study, EV-enriched fractions derived from MSCs and NSCs generated from the same hiPSC line were compared in terms of production yield, protein composition, and functionality. Functional effects were assessed using two hiPSC-derived cellular models relevant to AD: brain endothelial cells (BECs) and astrocytes carrying the *PSEN2* N141I mutation associated with autosomal dominant familial AD, alongside matched isogenic controls. The *PSEN2* N141I mutation has been associated with altered neuronal activity [23], astrocyte reactivity [24], and changes in BEC metabolism and phenotype [25,26]. Because BBB dysfunction and astrocyte dysregulation are implicated in early AD pathology, these models provide complementary systems for investigating EV effects on vascular and glial dysfunction. This study aimed to determine how parental cell source influences EV characteristics and their ability to modulate AD-associated responses.

## 2. Results

### 2.1 hiPSCs were successfully differentiated to MSCs and NSCs

hiPSCs (isogenic controls of *PSEN2* N141I mutation, KOLF2.1J cell line) were successfully differentiated into MSCs and NSCs (Figure 1). MSCs displayed the expected surface marker profile with greater than 95% of cells expressing CD73 and CD105, and fewer than 2% expressing negative markers CD45, CD34, HLA-DR, CD14, and CD19. The MSCs also demonstrated tri-lineage differentiation potential, as indicated by positive staining for osteogenic, adipogenic, and chondrogenic differentiation. NSC identity was confirmed by immunostaining for Nestin, Sox2, and Pax6. Previous characterization of these cells demonstrated expression of these markers by approximately 84%, 89%, and 67% of cells, respectively, as well as successful differentiation into functional neuronal cells [27]. Cell counts indicated that both cell populations remained in the exponential growth phase during the EV collection period (up to day 5 for MSCs and up to day 6 for NSCs).

**Figure 1.**
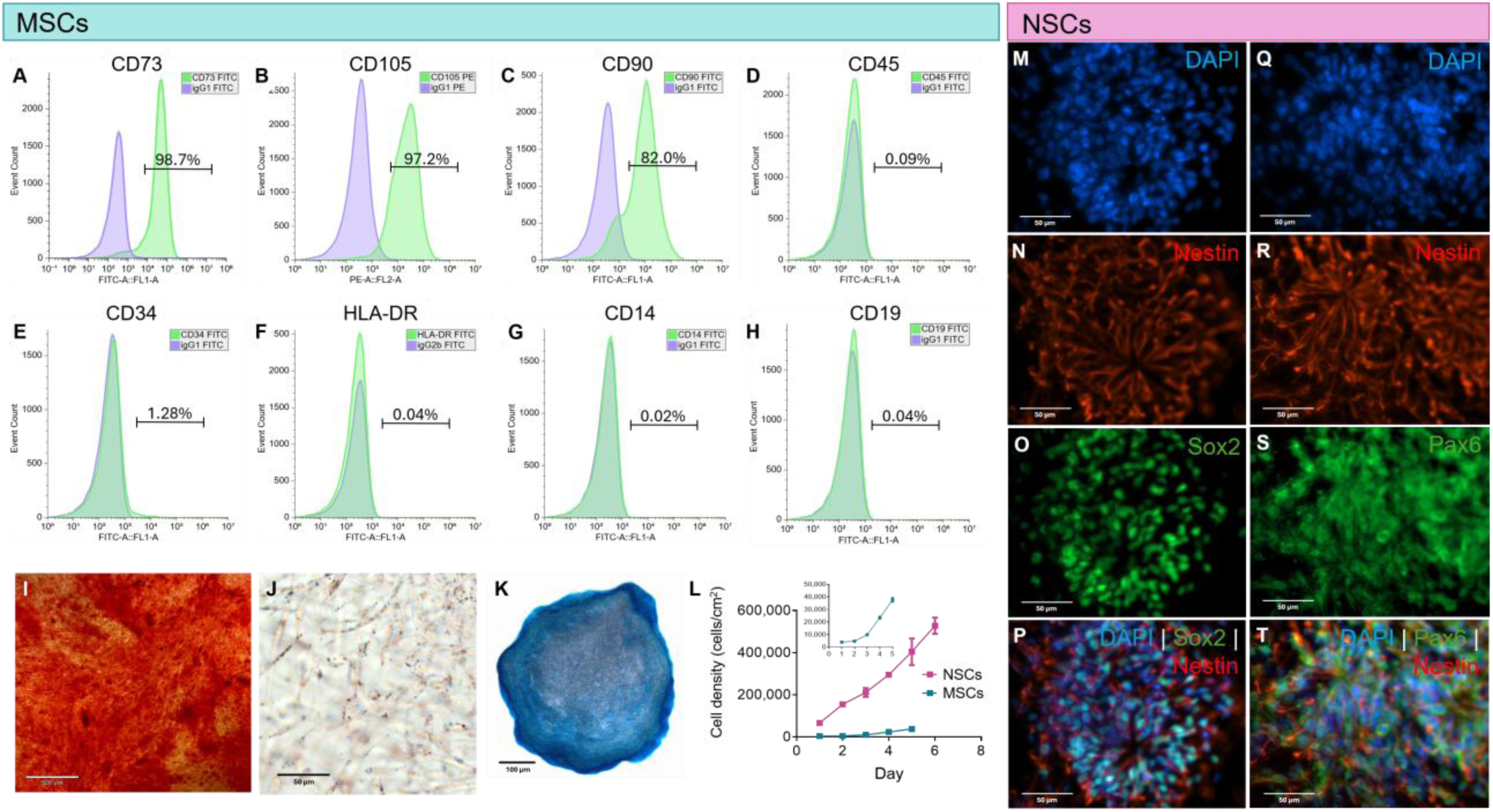
Characterization of MSCs and NSCs. Flow cytometry demonstrated positive expression of CD73 (**A**), CD105 (**B**), and CD90 (**C**), and negative expression of CD45 (**D**), CD34 (**E**), HLA-DR (**F**), CD14 (**G**), and CD19 (**H**) in MSCs. Histograms show isotype controls in purple against samples in green, with % positive expression shown. Differentiation of MSCs to osteocytes, adipocytes, and chondrocytes was demonstrated through positive staining for calcium deposits via Alzarin Red S (**I**), lipid droplets via Oil Red O (**J**), and proteogylcans via Alcian Blue (**K**). Growth kinetics of MSCs and NSCs demonstrated that both cell lines appeared to remain in the exponential phase of growth during culture and EV collection (**L**). Inset graph shows the zoomed in MSC growth curve. Robust staining for NSC-positive markers Nestin (**N, R**), Sox2 (**O**), and Pax6 (**S**) was seen for NSCs, with high overlap for all cells demonstrated by concurrence with DAPI (**M, Q**) shown in merged images (**P, T**).

### 2.2 EV fractions derived from MSCs and NSCs varied in yield and apparent purity

EV-enriched fractions were isolated from conditioned media (CM) of MSCs and NSCs using differential ultracentrifugation. Cells at the same passage were used to minimize differences associated with time in culture. Each cell type was maintained in its respective serum-free medium, and CM was collected beginning on day 2. Transmission electron microscopy (TEM) confirmed the presence of vesicular structures with cup-shaped morphology in both preparations (Figure 2A,B). Nanoparticle tracking analysis (NTA) identified particles with a size range commonly reported for small EVs (<200 nm; Figure 2C,D). Total particle concentrations were similar between the two fractions (Figure 2E), with NSC-EV preparations containing larger particles than MSC-EV preparations (median size of 147 ± 2 nm compared to 118 ± 2 nm) (Figure 2F). Despite similar particle concentrations, total protein content was approximately 5-fold higher in NSC-EV fractions (Figure 2G). This was accompanied by a 2-fold lower particle-to-protein ratio compared with MSC-EV fractions (Figure 2H), indicating a lower apparent purity based on this measure. Multiplex analysis of lysed fractions also demonstrated higher concentrations of EV-specific proteins CD63 and CD81 in the MSC-EV fractions when normalized to the volume of originating CM, with approximately 2.3-fold higher CD63 and 7.4-fold higher CD81 (Figure 2I-K). As MSCs were maintained at a lower cell density than NSCs, normalization to cell number indicated a much more substantial difference in EV-associated yield (25-fold increase in CD63 and an 80-fold increase in CD81; Figure S1). The concentrations of non-EV-associated proteins GAPDH, calreticulin, and argonaute-2 (ago-2) in the isolated fractions were comparable to those measured in fresh, unconditioned medium subjected to the same isolation process (Figure 2L-N), indicating minimal contamination above the background contributed by the respective culture media.

**Figure 2.**
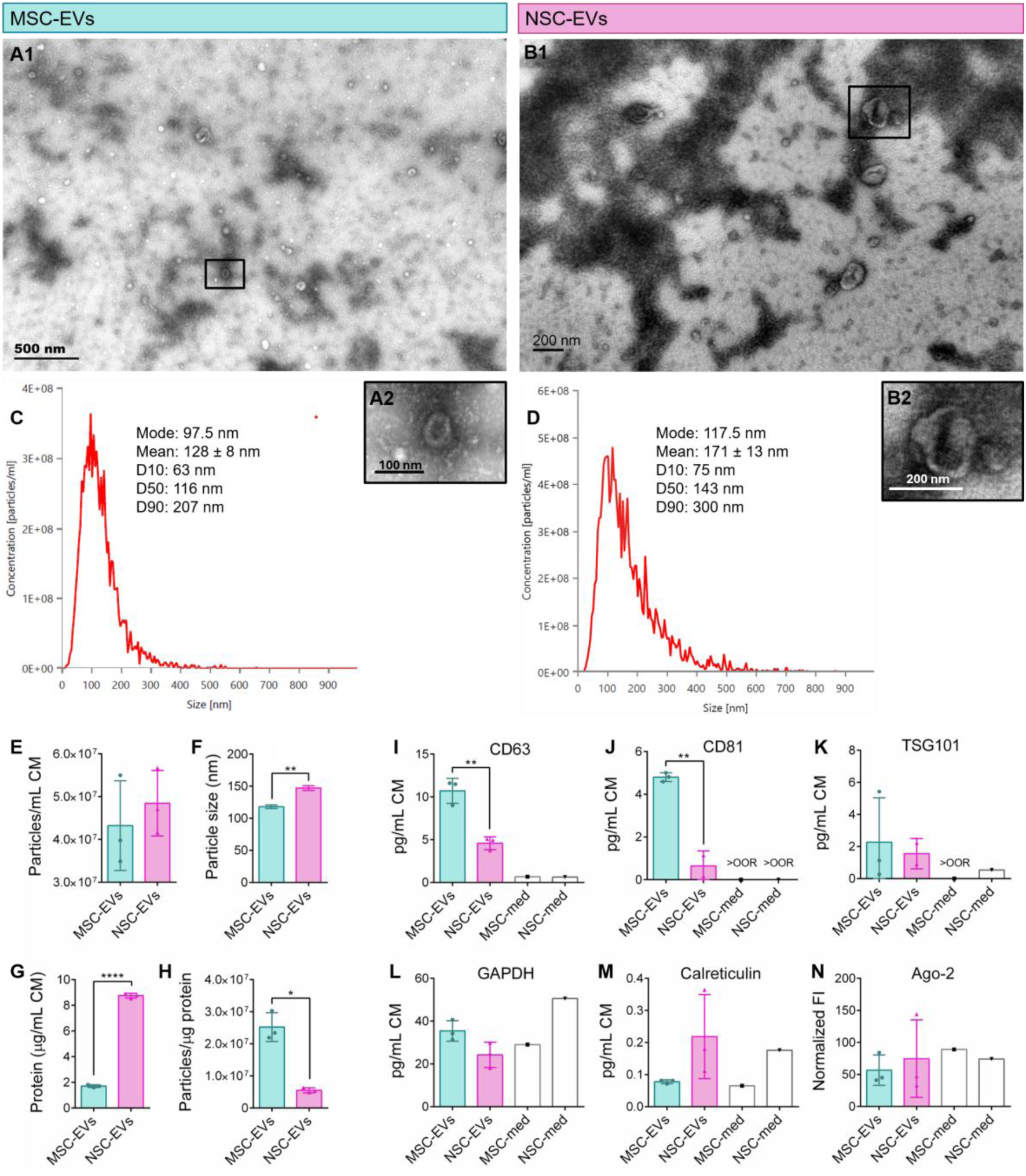
Characterization of EVs isolated from MSCs and NSCs. Transmission electron microscopy (TEM) images of EVs isolated from MSCs (**A1, A2**) and NSCs (**B1, B2**) showed the characteristic cup-shape morphology of EVs. Nanoparticle tracking analysis (NTA) demonstrated similar particle concentrations in EV fractions (**C, D, E**), with larger particles observed in NSC preparations, measured by median particle size (**F**). Protein content was higher in NSC-EV fractions (**G**), leading to lower purity measured by the ratio of particles per μg protein (**H**). Concentrations of EV markers CD63 (**I**), CD81 (**J**), and TSG101 (**K**) were higher in MSC-EV fractions. Concentrations of non-EV proteins GAPDH (**L**), calreticulin (**M**), and ago-2 (measured by fluorescence intensity: FI) (**N**) were equivalent to those found in fresh medium (MSC-med, NSC-med) having undergone the same isolation process. Bar graphs represent mean ± standard deviation. * p < 0.05, ** p < 0.01, ****, p < 0.0001.

### 2.3 Proteomic profiling revealed distinct protein compositions in MSC- and NSC-derived EV fractions

Mass spectrometry and multiplex analyses revealed significant differences in the protein composition of MSC- and NSC-EV fractions (Figure 3). A higher abundance of proteins was identified in MSC-EV fractions (Figure 3C), with approximately 92% of all identified proteins in both fractions found in ExoCarta [28] and/or Vesiclepedia [29] online databases (Figure 3D, Table S3).

**Figure 3.**
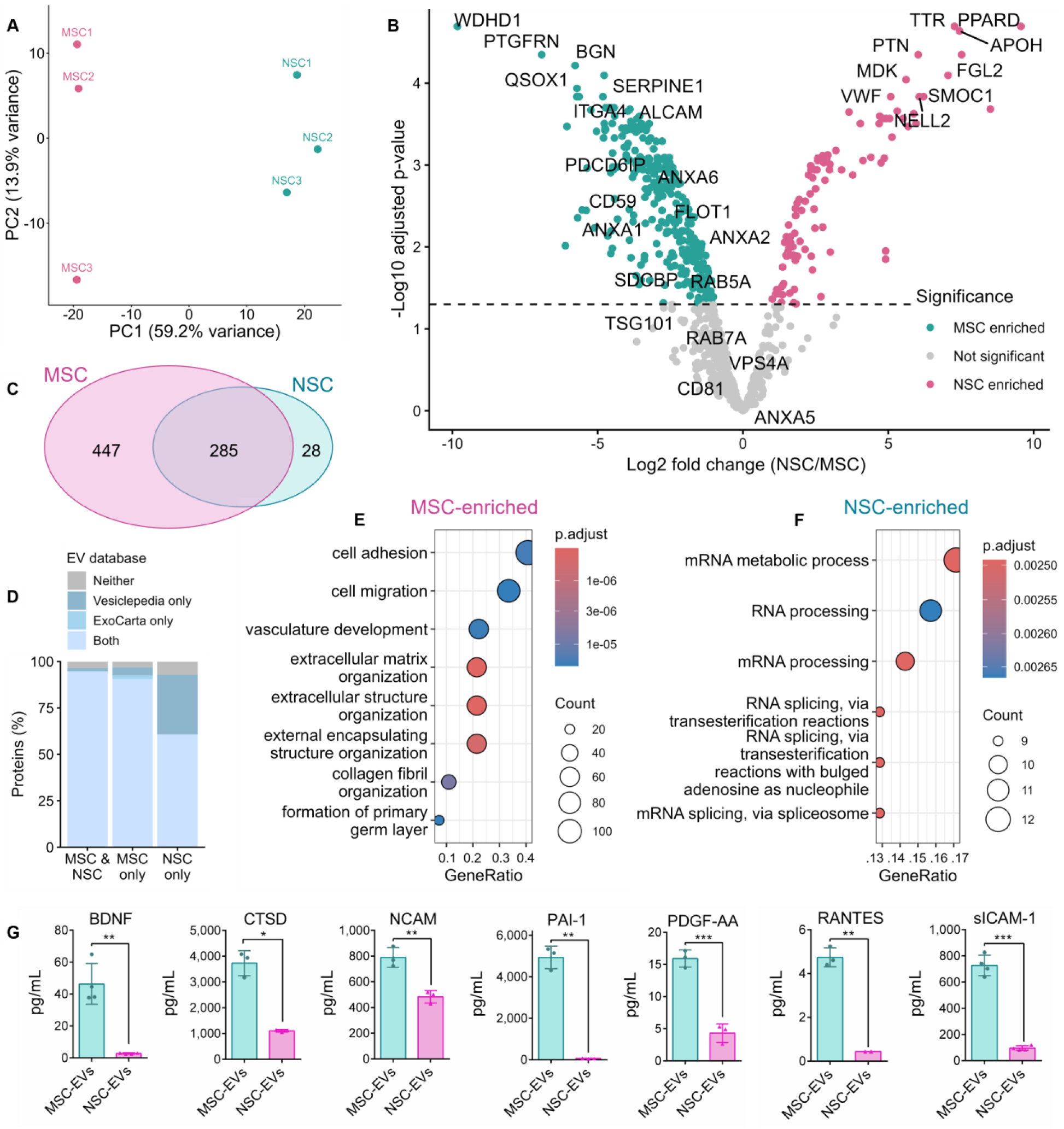
Proteomics analysis of EVs isolated from MSCs and NSCs. Principle component (PC) analysis showed high variance across cell sources and grouping of source-specific replicates (**A**). Differential protein analysis demonstrated enrichment of proteins in MSC- and NSC-derived EV fractions (**B**). MSC-EV fractions contained a higher abundance of proteins, seen in a Venn diagram of the total identified proteins from each cell source (**C**), with the majority mapping to Vesiclepedia and ExoCarta databases (**D**). Gene ontology analyses found MSC-EV fractions to be enriched in proteins involved in cell adhesion and migration, vasculature development, extracellular matrix organization, and germ layer formation (**E**), while NSC-EV fractions were enriched in mRNA and RNA processing proteins (**F**). Multiplex protein analysis confirmed MSC-EV fractions to contain higher concentrations of neurotrophic and immunomodulatory proteins (**G**). Bar graphs represent mean ± standard deviation. * p < 0.05, ** p < 0.01, *** p < 0.001.

Differential protein analysis identified proteins enriched in each fraction (Figure 3B). Proteins enriched in MSC-EV fractions included WD repeat and HMG-box DNA-binding protein 1 (WDHD1), prostaglandin F2 receptor inhibitor (PTGFRN), programmed cell death 6-interacting protein (PDCD6IP; commonly known as ALIX), annexin A6 (ANXA6), flotillin-1 (FLOT1), syndecan binding protein (SDCBP), Ras-related protein Rab-5A (RAB5A), biglycan (BGN), quiescin sulfhydryl oxidase 1 (QSOX1), integrin subunit alpha 4 (ITGA4), activated leukocyte cell adhesion molecule (ALCAM), ANXA2, plasminogen activator inhibitor-1 (PAI-1; encoded by SERPINE1), CD59, and ANXA1. These proteins are associated with a range of cellular processes, including DNA repair and cell-cycle regulation, EV biogenesis, extracellular matrix (ECM) organization, cell adhesion, and immune regulation. Gene ontology (GO) analysis of enriched proteins identified terms related to cell adhesion and migration, vasculature development, ECM organization and structure, and germ layer formation (Figure 3E).

Proteins enriched in NSC-EV fractions included peroxisome proliferator-activated receptor delta (PPARδ), transthyretin (TTR), midkine (MDK), SPARC-related modular calcium-binding protein 1 (SMOC1), pleiotrophin (PTN), fibrinogen-like protein 2 (FGL2), apolipoprotein H (APOH), Von Willebrand factor (VWF), and neural epidermal growth factor-like protein 2 (NELL2). These proteins have been associated with metabolic regulation, protein metabolism including amyloid clearance, vascular function, immune modulation, and neuronal activity. GO analysis identified enrichment of terms associated with mRNA and RNA processing (Figure 3F).

Multiplex analysis of lysed fractions further identified significantly higher concentrations of brain-derived neurotrophic factor (BDNF), cathepsin D (CTSD), neural cell adhesion molecule 1 (NCAM), PAI-1, platelet-derived growth factor (PDGF)-AA, CCL5 (RANTES), and soluble intercellular adhesion molecule-1 (sICAM-1) in MSC-EV fractions (Figure 3G). BDNF was detected in NSC culture medium but was not enriched in the corresponding NSC-EV fractions (data not shown).

As a secondary analysis, GO enrichment was performed on proteins detected exclusively in either MSC- and NSC-EV fractions using Vesiclepedia as the reference dataset (Figure S2). Proteins identified exclusively in MSC-EV fractions were enriched in processes associated with cell migration and motility, blood vessel morphogenesis, ECM organization, and cell-matrix adhesion. Proteins identified exclusively in NSC-EV fractions were associated with fat cell differentiation, neuron ensheathment, regulation of oligodendrocyte differentiation, and maternal placenta development. Analysis of proteins associated with EV-related annotations also identified differences between the two fractions, with greater enrichment of several EV-associated proteins in MSC-EV fractions. Differences in the abundance of common contaminants such as ribosomal proteins and histones were also observed between the preparations (Figure S3).

### 2.4 MSC- and NSC-EV fractions modulated responses in LPS-challenged AD BECs

*PSEN2*-mutant (AD) and matched isogenic control hiPSCs were differentiated into brain endothelial cells (BECs). Differentiation was confirmed by immunostaining for tight junction proteins, and active transporters glucose transporter type 1 (GLUT-1) and P-glycoprotein (P-gp) (Figure S4). BECs were exposed to lipopolysaccharide (LPS), with or without MSC- and NSC-EVs, for 24 h to assess the effects of EV fractions under inflammatory stress.

LPS exposure reduced expression of tight junction proteins Occludin and Claudin-5 in both control and AD BECs (Figure 4A-D). ZO-1 expression was reduced following LPS exposure in control BECs and was lower in AD BECs compared to control cells (Figure 4E). No significant differences in GLUT-1 expression were observed between conditions (Figure 4F). Treatment with either MSC- or NSC-EVs increased Occludin expression in LPS-challenged cells, while increased Claudin-5 expression was observed only following treatment with NSC-EVs. MTT measurements showed no significant differences in cellular metabolic activity between conditions (Figure S4F). Spontaneous LDH release was higher in AD BECs exposed to LPS, indicating increased cellular damage, and was reduced following treatment with either EV fraction (Figure 4G). JC-1 staining demonstrated a reduction in mitochondrial membrane potential in LPS-challenged AD BECs. Treatment with NSC-EVs showed a trend toward increased mitochondrial membrane potential, although this difference was not statistically significant (Figure 4H). DCFDA/H_2_DCFDA staining indicated no significant differences in reactive oxygen species (ROS) across conditions (Figure 4I). Cytokine analysis identified changes in interleukin (IL)-8, monocyte chemoattractant protein (MCP)-1, and tumour necrosis factor (TNF)-α concentrations in the culture media (Figure 4J-L). LPS exposure increased TNF-α concentration in both control and AD BECs, while IL-8 and MCP-1 concentrations decreased. Neither EV fraction prevented the LPS-associated increase in TNF-α, whereas treatment with MSC-EVs returned MCP-1 concentrations toward baseline levels.

**Figure 4.**
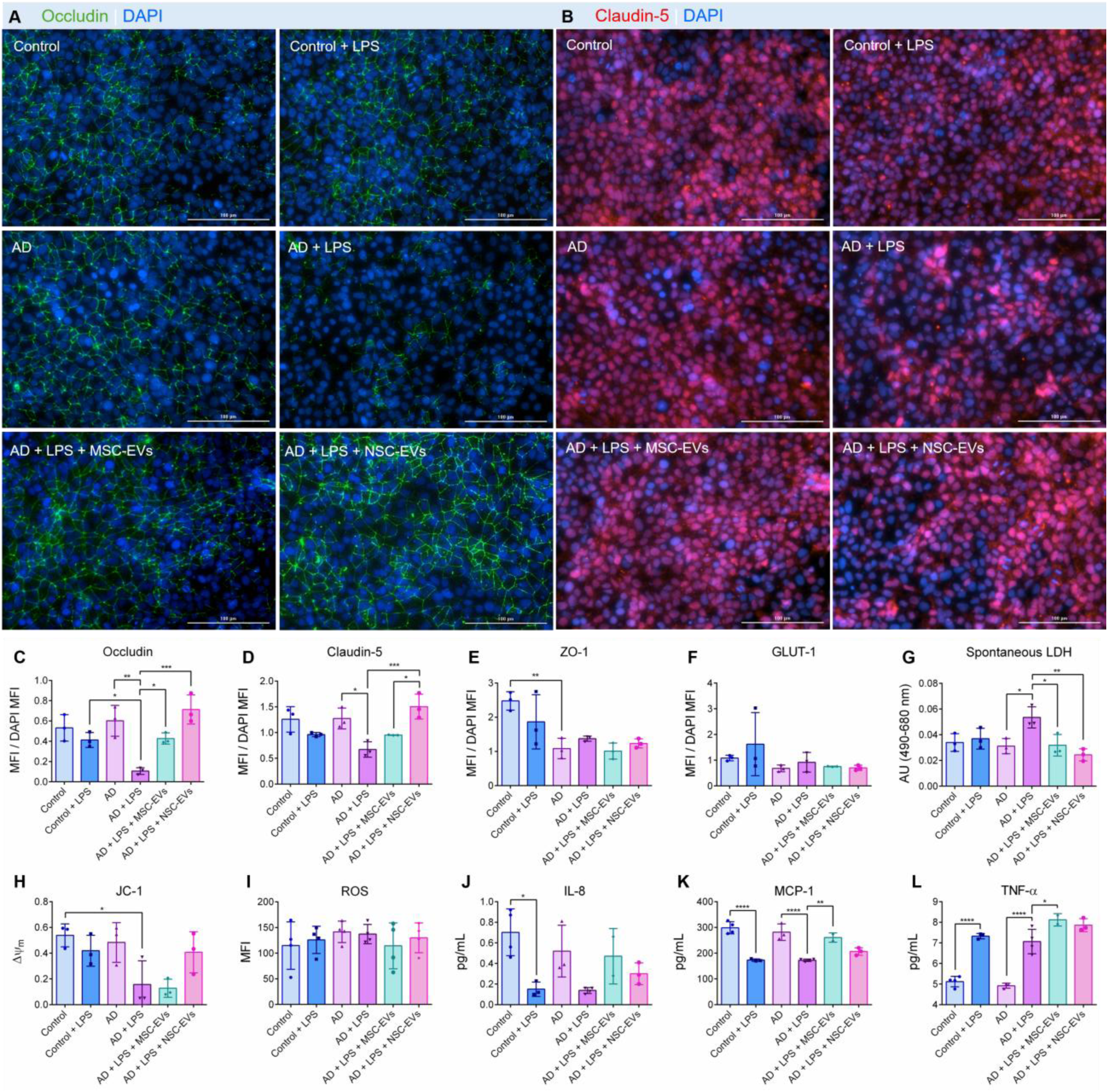
Effect of MSC- and NSC-EVs on LPS-challenged hiPSC-derived BECs. ICC images of control and PSEN2 (AD) BECs revealed differential expression of Occludin (**A**) and Claudin-5 (**B**) with or without LPS and EV treatments. Mean fluorescent intensity (MFI) normalized to DAPI was quantified for Occludin (**C**), Claudin-5 (**D**), ZO-1 (**E**), and GLUT-1 (**F**). Cellular damage was measured by spontaneous LDH release (**G**), mitochondrial membrane potential (ΔΨ_m_) by JC-1 staining (**H**), ROS by DCFDA/H_2_DCFDA staining (**I**), and inflammatory response by the concentration of cytokines IL-8 (**J**), MCP-1 (**K**), and TNF-α (**L**) in the culture media. Bar graphs represent mean ± standard deviation. * p < 0.05, ** p < 0.01, *** p < 0.001, ****, p < 0.0001.

### 2.5 MSC- and NSC-EV fractions modulated Aβ-challenged responses in AD astrocytes

AD and matched isogenic control hiPSCs were differentiated into astrocytes. Astrocyte identity was confirmed by immunostaining for astrocyte markers GFAP and GLAST (Figure S5A). Astrocytes were exposed to Aβ42 oligomers, with or without MSC- or NSC-EV fractions, for 24 h to assess the effects of EVs in an AD-relevant challenged environment. Aβ42 oligomers were added at a low-moderate dose (250 nM) aiming to induce astrocyte reactivity without cell death.

Aβ42 exposure was associated with changes in astrocyte morphology and increased DNA/RNA damage-associated staining (Figure 5). Both MSC- and NSC-EV treatments reduced the Aβ42-associated morphological changes, as assessed quantitatively by GFAP-positive area normalized to the number of nuclei per image (Figure 5 A,D,E). Only MSC-EV treatment significantly reduced DNA/RNA damage-associated staining, although a downward trend was also observed following NSC-EV treatment (Figure 5B,F). Mitochondrial membrane potential was assessed using JC-1 staining and quantified as the ratio of red aggregate to green monomer fluorescence (Figure 5C,G). No significant differences were detected between conditions, although Aβ42 exposure was associated with a trend toward reduced mitochondrial membrane potential, with a corresponding trend toward recovery following NSC-EV treatment. The number of nuclei per image was used as an indirect measure of cell density. Aβ42 exposure was associated with a small, non-significant increase in nuclei number, which was reduced toward control levels following treatment with either EV fraction (Figure 5H). Soluble Aβ42 concentrations were also measured in the culture medium. Lower extracellular Aβ42 concentrations were detected following Aβ42 exposure compared to those treated with EVs, or control astrocytes following the same Aβ42 exposure, though differences were insignificant (Figure 5I).

**Figure 5.**
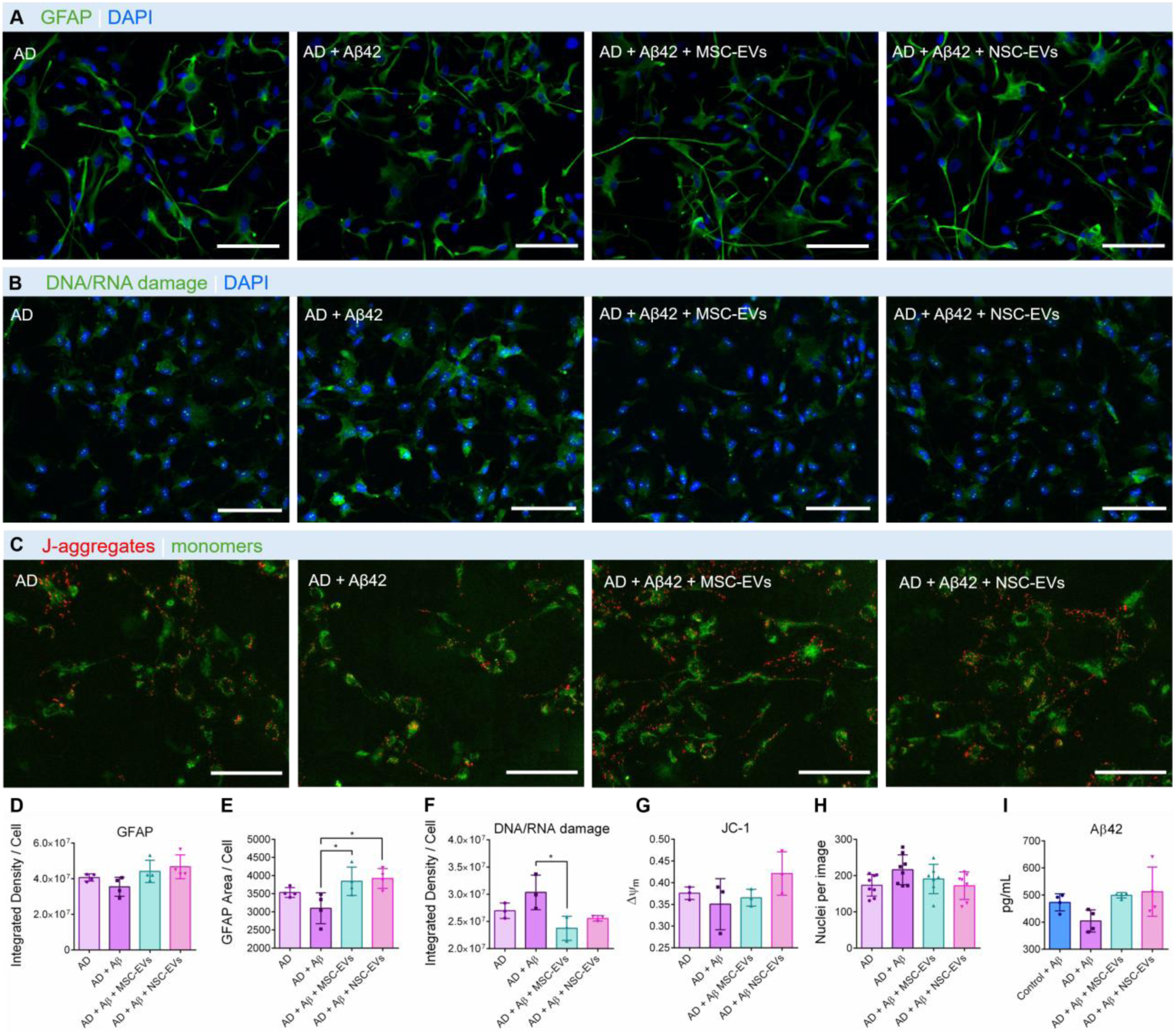
Effect of MSC- and NSC-EVs on Aβ-challenged hiPSC-derived astrocytes. ICC images of PSEN2 (AD) astrocytes stained for GFAP (**A**) and DNA/RNA damage (**B**) challenged with Aβ42 oligomers for 24 h with and without MSC- and NSC-EVs (scale bar = 50 μm). JC-1 staining (**C**) revealed trending differences in mitochondrial membrane potential across conditions (scale bar = 50 μm). Differences between conditions were quantified by integrated density per cell for GFAP (n=3 over 2 individual differentiations) (**D**), GFAP area per cell (n=3 over 2 individual differentiations) (**E**), integrated density per cell for DNA/RNA damage (n=3 over 2 individual differentiations) (**F**), mitochondrial membrane potential as the ratio of aggregate (red)/monomer (green) staining using JC-1 (n=3) (**G**), nuclei per image as a measure of cell density (**H**), and the quantity of Aβ42 in the expended media (n=4) (**I**). Bar graphs represent mean ± standard deviation. * p < 0.05.

Similar trends were observed in control astrocytes (Figure S5). AD astrocytes had higher GFAP staining per cell compared to control astrocytes (Figure S5D). Similarly, staining for oligomeric Aβ42 in control and AD astrocytes with and without exposure to Aβ42 revealed differences, where the ratio of intracellular Aβ42 in challenged versus non-challenged conditions was significantly higher in AD astrocytes than in control astrocytes (Figure S5E).

## 3. Discussion

Stem cell-derived EVs from MSCs and NSCs have previously demonstrated beneficial effects in preclinical models of AD. Reported outcomes include improved learning and memory, reduced Aβ accumulation and tau phosphorylation, and modulation of apoptosis, neuroinflammation, and oxidative stress [21,22,30–36]. However, direct comparisons of EVs from stem cell sources remain limited. One study compared MSC- and NSC-EVs in an intracerebral hemorrhage mouse model and primary neurotoxic reactive astrocytes, reporting NSC-EVs to have increased protective effects, compared on a basis of particle concentration [37]. Another study compared MSC- and NSC-EVs in a murine stroke model and reported greater therapeutic effects with NSC-EVs, although what dose was evaluated and what basis the EVs were compared against is unclear [38]. Notably, the same study also reported higher EV recovery from MSC-CM, highlighting the importance of considering both biological activity and production yield when comparing EV sources.

The present study compared EV-enriched fractions derived from MSCs and NSCs generated from the same hiPSC line, thereby minimizing genetic variability associated with different donors. In addition to characterizing particle and protein profiles, this study considered EV recovery relative to the volume of CM used for production, a relevant consideration for future bioprocess development. Both cell sources produced EV fractions with distinct yields, purity, and protein compositions. Functionally, both EV populations demonstrated protective effects in human AD-relevant cell models, with some differences observed in individual outcomes, suggesting differences in their biological activity, likely reflective of their distinct compositions.

hiPSC-derived cells harbouring the *PSEN2* N141l mutation were used to investigate these effects in a disease-relevant cellular background. Although animal models have been essential to AD research, they do not fully reproduce the complexity of human disease or all aspects of its early pathology [39]. hiPSC-derived cells provide a complementary approach for studying cell-specific responses, and those differentiated into cells of the central nervous system have been shown to closely mimic human AD-associated pathology [24].

### 3.1 Differences in yield, apparent purity, and protein composition

EV fractions isolated from MSCs and NSCs differed in measures of recovery, purity, and protein composition. MSC-EV fractions had higher concentrations of EV-associated proteins relative to the volume of CM (2.3-fold higher CD63, 7.4-fold higher CD81), suggesting greater recovery of EVs from MSC cultures. Higher recovery was observed despite the lower cell density of MSC cultures; therefore, normalization to cell number indicated substantially higher EV yield per cell from MSCs (25-fold CD63, 80-fold CD81), consistent with prior work [38]. In contrast, NSC-EV fractions contained significantly more protein and had a lower particle-to-protein ratio, which likely reflects greater co-isolation of non-EV-associated proteins, consistent with the higher protein content of the corresponding NSC culture medium.

Proteomic analyses further demonstrated differences in the relative protein composition of the two preparations. Considering proteins present in only one of the two cell sources, MSC-EV fractions contained proteins associated with stromal function and ECM maintenance, consistent with previous proteomic studies of MSC-derived preparations [40–42]. In contrast, NSC-EV fractions contained proteins involved in ensheathment of neurons and regulation of oligodendrocyte differentiation, reflecting a potential protective role in neurodegenerative conditions. Oligodendrocyte-related annotations are of potential interest in AD, where changes in oligodendrocyte and oligodendrocyte precursor cell phenotypes have been associated with disease progression [43]. Further functional studies could determine whether these protein profiles translate into effects in oligodendrocyte populations. Several proteins previously identified in NSC-EV preparations were also detected in the present study, including agrin, pentraxin 3 (PTX3), hemopexin, galectin-3-binding protein (Gal-3BP), and nidogen-1, all recognized as potentially useful cargo for treating neurodegenerative conditions [44]. Interestingly, in the present study, agrin, PTX3, Gal-3BP, and nidogen-1 were more abundant in MSC-EV fractions, whereas hemopexin was detected in all three NSC-EV preparations but only one MSC-EV preparation. Catalase, previously implicated in the therapeutic effects of MSC-EVs [32], was detected in both preparations and was more abundant in NSC-EV fractions, whereas growth differentiation factor 15 (GDF-15), another protein associated with reported MSC-EV effects [31] was not detected.

Comparing differentially abundant proteins between MSC- and NSC-EV fractions, MSC-EV fractions contained a higher relative abundance of several proteins with reported roles in cellular repair and immune regulation, including WDHD1, CD59, and ANXA1. WDHD1 is involved in DNA replication and genome maintenance, while CD59 regulates complement-mediated cell damage [45]. ANXA1 has been implicated in maintaining BBB function and regulating inflammatory responses in glial cells [46]. These proteins represent potential candidates for further investigation, particularly in relation to the reduced DNA/RNA damage observed in Aβ-challenged astrocytes treated with MSC-EV fractions. The multiplex analysis also identified higher concentrations of neuroprotective proteins including BDNF and sICAM1 in MSC-EV fractions. BDNF has established roles in neuronal survival, synaptic plasticity, metabolic resilience, and neuroinflammation modulation [47], while sICAM1 has been associated with pathways involved in Aβ responses, including increasing levels of anti-apoptotic proteins and the Aβ-degrading enzyme, neprilysin [48]. Some proteins with potential negative effects were also higher in MSC-EV fractions, including PAI-1, implicated in Aβ pathology and neural progenitor cell dysfunction [49].

NSC-EV fractions were enriched in several proteins with reported roles in metabolic regulation, amyloid clearance, BBB maintenance, neuroprotection, and immune modulation, including PPARδ, TTR, MDK, SMOC1, and PTN. PPARδ has been associated with regulation of inflammatory signaling, suppression of Aβ and tau pathology, and restoration of insulin resistance and mitochondrial dysfunction in stressed neurons [50,51]. TTR can bind Aβ and may influence its aggregation and clearance [52], while MDK and SMOC1 have been implicated in processes related to reducing Aβ plaque and fibril formation [53,54]. PTN has been associated with neuronal survival, neurogenesis, and inflammatory regulation, although its effects appear to depend on the biological context [55,56]. APOH and VWF were also enriched in NSC-EV fractions and have been associated with vascular processes, including microvascular dysfunction [57,58]. These findings further demonstrate that the two EV preparations contain distinct protein profiles, each including proteins that could have promising therapeutic roles in AD and other neurodegenerative conditions.

Several considerations are important when interpreting these proteomic findings. EV production was compared to respective cell-specific serum-free media that is widely used and commercially available to provide a realistic point of comparison. However, the use of different serum-free media for each cell source is an important consideration, as medium composition can influence both EV recovery and the co-isolation of non-EV components [59]. The present comparison therefore reflects the performance of each cell source under its respective culture conditions. Mass spectrometry was performed using equal peptide input, meaning that the results describe relative protein composition rather than total protein recovery and need to be interpreted considering the higher total protein content of NSC-EV fractions. Additionally, differential ultracentrifugation, used herein, can also co-isolate soluble proteins and other non-EV material. Consequently, the proteins identified should be considered components of the isolated fractions rather than confirmed EV cargo. Additional purification and orthogonal validation are needed to establish their association with EVs and determine whether individual proteins contribute to the observed functional effects. Finally, the current study used a single hiPSC genetic background. Evaluation of different donor cell lines for EV production would help establish whether the observed differences are consistent across donors and sexes and aid in selection of an optimal EV-producing cell line, particularly given reported donor-dependent variation in MSC-EV composition [60].

Further characterization of RNA and lipid content would also provide a more comprehensive comparison of the two EV sources. Several RNAs, including circ-Epc1, miR-21, miR-155, miR-126-3p, miR-223-3p, miR-485, miR-17, miR-322, miR-125a, miR-125b, and miR-124 have been implicated in the effects of MSC- and NSC-derived EVs in preclinical AD models [21,30,33,36]. In addition, optimization of culture conditions may provide an opportunity to modify EV composition and biological activity. It is well established that MSCs produce EVs with enhanced therapeutic effects when cultured under stressed conditions such as hypoxia or exposure to inflammatory conditions [8,9]. Although less extensively investigated in NSCs, hypoxic culture and heat-shock have also been reported to modify NSC-EV associated effects and protein profiles [61,62]. Therefore, further optimization of culture parameters for EV production, alongside validation of EV cargo will contribute to the translation of novel therapeutics to manage AD.

### 3.2 Effects of MSC- and NSC-EV fractions on AD-associated BEC responses

The BBB is formed by BECs connected through tight junctions which regulate the exchange of substances between blood circulation and the brain. BBB dysfunction, including increased BBB permeability, loss of tight junctions, and impaired metabolism, is an early predictor of AD and other neurodegenerative disorders [63]. Systemic inflammation and infection have further been proposed as potential contributors to neuroinflammation and AD-associated pathology. In particular, the endotoxin hypothesis proposes that exposure to LPS, including through peripheral infection or gut dysfunction, may contribute to inflammatory processes associated with AD [64]. LPS exposure has been shown to increase Aβ production and aggregation, tau phosphorylation, neuroinflammation, and synaptic dysfunction [64]. In the present study, LPS exposure produced different responses in AD and control BECs, with greater evidence of cellular injury in AD BECs. This is consistent with previous work demonstrating altered and stress-sensitive endothelial phenotypes associated with the *PSEN2* N141I mutation [26]. These findings support that mutations to *PSEN2* may influence BBB resilience to systemic stressors and highlights the importance of using disease-relevant cellular models when evaluating potential therapeutics.

Both MSC- and NSC-EV fractions increased Occludin expression in LPS-challenged BECs, with NSC-EVs having a more pronounced effect, and increased Claudin-5 expression was observed only following NSC-EV treatment. These results align with prior studies that have shown enhanced tight junction expression or permeability of BECs following treatment with either NSC- or MSC-EVs [65–67]. A prior study found that only EVs derived from MSCs cultured in hypoxic conditions (3% O_2_) significantly upregulated tight junction gene expression levels in BECs, noting again the importance of optimization of culture conditions for specific applications [65]. In the current study, additional endpoints were measured to determine if differences in metabolism or inflammatory state were altered and could be rescued by EV treatments. AD BECs exposed to LPS showed increased spontaneous LDH release, consistent with greater cell membrane damage, which was reduced by both EV fractions. The cytokine response to LPS was also notable. Although TNF-α concentrations increased in both control and AD BEC cultures as expected, IL-8 and MCP-1 concentrations decreased at the 24 h endpoint. This response differs from the increases often reported following inflammatory stimulation and may reflect differences in cell type, stimulation conditions, or the timing of cytokine release. Reduced IL-8 and MCP-1 concentrations may reflect an earlier transient increase, altered cytokine production, or other changes in BEC signaling related to differing kinetics and/or feedback mechanisms. However, treatment with MSC-EVs shifted IL-8 and MCP-1 concentrations toward baseline, reflecting potential regulation of inflammatory signaling. Together, these findings suggest that EVs can modulate BEC responses to inflammatory stress.

Limitations of the BEC model should be considered. In the current study, a widely used protocol to generate iPSC-derived BEC-like cells was used, and the cells expressed BEC-associated markers and demonstrated a similar permeability to fluorescein (1 x 10^-6^ cm/s) as has been previously reported [68]. However, BEC differentiation protocols yield both epithelial and endothelial cells, rather than a pure population, and epithelial phenotypes were not tested. In addition, the absence of physiological shear stress under static culture conditions may influence their phenotype and barrier properties [26]. Future studies incorporating more comprehensive endothelial characterization, flow-based culture, and permeability measurements following EV treatment would help establish whether the observed changes in tight junction protein expression translate into functional improvements in barrier properties.

### 3.3 Effects of MSC- and NSC-EV fractions on AD-associated astrocyte responses

Astrocytes play an essential role in maintaining synaptic function, regulating inflammation, and supporting metabolic and oxidative homeostasis in the brain, including Aβ clearance [69]. Dysfunctional astrocyte responses can therefore contribute to the inflammatory and oxidative environment associated with AD [69]. Prior studies have reported NSC-EVs to inhibit the secretion of pro-inflammatory cytokines from LPS-induced astrocytes [70] and to suppress reactive astrocyte neurotoxicity [37], thereby demonstrating multiple contributions that aim to maintain astrocyte homeostasis. Notably, when compared to MSC-EVs, NSC-EVs were shown to have a significantly more protective effect, increasing astrocyte survival and reducing C3 expression compared to both control and MSC-EV treatments, which was attributed to miR-124-3p within NSC-EVs [37]. In the present study, MSC- and NSC-EVs were tested in astrocytes with an AD-relevant *PSEN2* N141l mutation and challenged with Aβ oligomers. Astrocytes derived from hiPSC lines harbouring the *PSEN2* N141l mutation have previously been reported to exhibit atrophied morphology, increased GFAP expression, and increased secretion and phagocytosis of Aβ [24]. In the present study, AD astrocytes also showed increased GFAP and Aβ staining compared to isogenic controls.

Exposure to Aβ42 oligomers was associated with increased staining for markers of oxidative damage to DNA/RNA. Treatment with MSC-EV fractions significantly reduced this staining, whereas NSC-EV fractions showed a similar but non-significant trend. Both EV fractions also altered GFAP-associated morphology in Aβ-challenged astrocytes, as quantified by changes in GFAP-positive area normalized to the number of nuclei, and visualized by increasing morphological complexity and process extension. No significant differences in mitochondrial membrane potential and nuclei number (as an indirect measure of cell density) were detected between conditions, although trends following Aβ exposure and EV treatment were observed. Aβ-challenged astrocytes appeared to have more cells and a lower concentration of Aβ42 in the culture media, which could indicate increased proliferation and phagocytosis associated with a reactive astrocyte phenotype, which was normalized by both EV populations. These findings suggest that EV fractions influence astrocyte responses associated with oxidative damage following Aβ exposure. The mechanisms underlying this effect remain unclear, although the distinct protein profiles of the two fractions provide candidates for further investigation.

An important consideration is that the astrocyte experiments were conducted across two separate differentiations to obtain sufficient cells for the planned analyses. While this led to some variability, it better captures reproducibility across batches of cells. All parameters were kept consistent including using the same passage and batch of NSCs, medium, seeding density, and passage timing. At the same time, differing rates of proliferation and differentiation between control and AD cell lines were seen which could influence comparisons between the two cell lines, therefore analyses were largely conducted independently. Future studies should aim to compare results against additional donors and conduct functional assays of Aβ uptake and degradation to validate the effects of EV treatment seen in the current study.

## 4. Conclusions

This study demonstrates that MSC- and NSC-EV fractions have distinct protein profiles and functional effects in hiPSC-derived AD models, highlighting EV source as an important consideration for therapeutic development. MSC-EV fractions contained higher concentrations of EV-associated proteins, demonstrating a difference in EV production capacity between the two cell sources. Despite differences in the abundance of EV-associated markers, both EV fractions modulated cellular responses in LPS-challenged BECs and Aβ-challenged astrocytes but demonstrated different functional advantages across the models. MSC-EV fractions showed greater recovery of selected EV-associated proteins and reduced oxidative nucleic acid damage in astrocytes, whereas NSC-EV fractions more effectively increased tight junction expression in BECs. Together, these findings demonstrate that MSC- and NSC-EV fractions have distinct, potentially complementary functional properties, with their relative advantages depending on the target cell type and therapeutic outcome. Further studies using additional donor lines, improved EV purification, and additional functional assays are needed to establish the mechanisms underlying these effects and evaluate their therapeutic potential in AD.

## 5. Methods and Materials

### 5.1 hiPSC cell lines and culture

hiPSCs harbouring a *PSEN2* N141I (SNV/WT) mutation and matched isogenic controls were purchased from the Jackson Laboratory (derived from the KOLF2.1J cell line, 55- to 59-year-old white male). All cell culture procedures were conducted in accordance with the Declaration of Helsinki and approved by the University of Victoria Health Research Ethics Board (20-0236; effective date: 7 May 2020). hiPSCs were expanded on six-well plates (Millipore Sigma) coated with Matrigel (Corning) in mTeSR™ Plus medium (STEMCELL Technologies). Following seeding or passaging (day 0), the medium was supplemented with RevitaCell™ (Advanced Tech Group Inc.) for the first 24 h. Medium was subsequently changed daily until cells reached approximately 80% confluence (typically day 3-4). Cells were passaged using ReLeSR™ (STEMCELL Technologies) and cryopreserved in KnockOut™ Serum Replacement (Gibco) containing 10% dimethyl sulfoxide (DMSO; Millipore Sigma).

### 5.2 Derivation of MSCs

hiPSCs were differentiated into MSCs using an established protocol from STEMCELL Technologies. Briefly, passage 7 hiPSCs were seeded as single cells on Matrigel-coated six-well plates at a density of 5 × 10^4^ cells/cm^2^ in mTeSR™ Plus medium supplemented with RevitaCell™ for the first 24 h. On day 1, the medium was replaced with fresh mTeSR™ Plus. From days 2-5, cells received daily medium changes with STEMdiff™ ACF Mesenchymal Induction Medium (MIM; STEMCELL Technologies). On days 6 and 7, the medium was replaced with MesenCult™-ACF Plus Medium (STEMCELL Technologies). Cells were passaged on day 8 using the Animal Component-Free Cell Dissociation Kit (STEMCELL Technologies) into Matrigel-coated six-well plates at a density of 5,000 cells/cm^2^. Daily half medium changes were performed until approximately 80% confluence was reached (day 13), after which cells were passaged again at the same seeding density. Following this passage, half medium changes were performed on day 3. Cells were subsequently passaged on days 16 and 20. Differentiation was assessed by flow cytometry and tri-lineage differentiation. For expansion, MSCs were seeded onto Matrigel-coated T-75 flasks at a density of 3,000 cells/cm^2^ in MesenCult™-ACF Plus Medium and passaged at approximately 70-80% confluence (day 4).

### 5.3 Derivation of NSCs

hiPSCs were differentiated into NSCs using an established protocol from STEMCELL Technologies, as previously described [27]. Briefly, passage 7 hiPSCs were seeded as single cells on Matrigel-coated six-well plates at a density of 2.5 × 10^5^ cells/cm^2^ in STEMdiff™ SMADi Neural Induction medium (NIM; STEMCELL Technologies) supplemented with RevitaCell™ (Advanced Tech Group Inc.) for the first 24 h. The medium was subsequently replaced daily with fresh NIM. Cells were passaged on days 6 and 13 using Accutase™ (STEMCELL Technologies). On day 19, NSCs were passaged and expanded on Matrigel-coated plates in STEMdiff™ Neural Progenitor Medium (NPM; STEMCELL Technologies), and cryopreserved in STEMdiff™ Neural Progenitor Freezing Medium (STEMCELL Technologies). Differentiation was assessed by immunocytochemistry (ICC) for NSC markers on day 20. For expansion, NSCs were seeded onto Matrigel-coated six-well plates at a density of 1.5 × 10^5^ cells/cm^2^ in NPM and passaged at approximately 90% confluence (day 5).

### 5.4 Flow cytometry

Flow cytometry was performed to assess surface marker expression of MSCs. Cells were washed with Dulbecco’s phosphate-buffered saline (DPBS), stained with Live/Dead Fixable Dye (Thermo Fisher Scientific; 1 µL/mL), and incubated in the dark on ice for 30 min. Cells were washed twice with DPBS and resuspended in Cell Staining Buffer (BioLegend). Aliquots containing 5 × 10^5^ cells were prepared, and 5 µL of each antibody (Table S1) was added to 100 µL of cell suspension. Samples were incubated in the dark on ice for 30 min, washed twice with DPBS, and fixed with 4% paraformaldehyde (PFA; Thermo Fisher Scientific) in the dark on ice for 15 min. Following fixation, cells were washed with Cell Staining Buffer and stored at 4°C. Samples were analyzed within 48 h using a CytoFLEX Flow Cytometer (Beckman Coulter), and data were analyzed using Floreada.io.

### 5.5 Tri-lineage differentiation of MSCs

Following differentiation, MSCs were expanded for two passages before assessment of tri-lineage differentiation into chondrocytes, osteoblasts, and adipocytes. Differentiation was performed using MesenCult™-ACF Chondrogenic, Osteogenic, and Adipogenic Differentiation Kits (STEMCELL Technologies), according to the manufacturer’s protocols.

For chondrogenic differentiation, 5 x 10^5^ cells were resuspended in 2 mL of chondrogenic differentiation medium (CDM), divided among four 15 mL tubes, and centrifuged at 300 g for 6 min to form cell pellets. Pellets were incubated for 3 days, after which an additional 0.5 mL of CDM was added to each tube. Every 3 days thereafter, the medium was completely replaced with fresh CDM. On day 21, pellets were washed twice with DPBS and fixed in 4% PFA for 2 h at room temperature. Following fixation, pellets were sequentially embedded in sucrose (5% for 1 h, 10% for 30 min, 15% for 30 min, 20% overnight at 4°C), followed by embedding in OCT (25%, 50%, 75% in 20% sucrose overnight at 4°C, 100% for 3 h). Samples were frozen overnight at -20°C and sectioned using a Leica CM1850 UV cryostat. Sections were stained with 1% Alcian Blue (ScienCell Research Laboratories) for 30 min, rinsed twice with tap water and twice with dH_2_O, and counterstained with 0.1% Nuclear Fast Red (ScienCell Research Laboratories) for 2 min. Sections were rinsed with tap water and immediately imaged on a Zeiss Axioskop microscope.

For osteogenic differentiation, cells were seeded onto Matrigel-coated six-well plates at a density of 8,000 cells/cm^2^ in MesenCult™-ACF Plus Medium. At 80-90% confluence, the medium was replaced with Osteogenic Differentiation Medium. Medium changes were performed every 3 days. On day 21, cells were washed twice with DPBS and fixed in 4% PFA for 30 min at room temperature. Cells were washed twice with dH_2_O, stained with 40 mM Alzarin Red S solution (pH 4.1; Millipore Sigma), incubated for 30 min, and washed three times with dH_2_O before imaging using an ECHO Revolve microscope.

For adipogenic differentiation, cells were seeded onto Matrigel-coated six-well plates at a density of 5,000 cells/cm^2^ in MesenCult™-ACF Plus Medium. At 90-100% confluence, the medium was replaced with Adipogenic Differentiation Medium. Medium changes were performed every 3 days. On day 27, cells were washed twice with DPBS and fixed in 4% PFA for 30 min at room temperature. Cells were washed twice with DPBS, once with 60% isopropanol for 5 min, and stained with Oil Red O (0.5% in isopropanol diluted 3:2 with dH_2_O; Millipore Sigma) for 10 min. Cells were washed four times with dH_2_O before imaging using an ECHO Revolve microscope.

### 5.6 EV isolation

EV-enriched fractions were isolated from serum-free CM collected from passage 3 MSCs and NSCs using differential ultracentrifugation. Passage 3 was defined by counting the first passage following differentiation (days 19-20) as passage 1. Cells from the same passage were used for EV collection to minimize differences associated with time in culture. CM was collected from MSCs on days 3-5 (12 mL per T-75 flask) and from NSCs daily on days 2-6 (2 mL per well in six-well plates). CM was centrifuged at 300 g for 6 min to remove cells, followed by centrifugation of the supernatant at 2,000 g for 10 min at 4°C to remove larger cell debris and apoptotic bodies. When not processed immediately, the resulting supernatant was stored at -80°C and subsequently thawed overnight at 4°C. The CM from each cell type was then pooled and centrifuged at 10,000 g for 30 min at 4°C using a 70 Ti rotor (11,700 rpm) to remove larger vesicles and remaining apoptotic bodies. The resulting supernatant (20-25 mL per tube) was ultracentrifuged at 100,000 g for 2 h at 4°C using a 70 Ti rotor (38,000 rpm) to pellet the small EV-enriched fraction.

The resulting pellet was resuspended in DPBS for nanoparticle tracking analysis (NTA) and transmission electron microscopy (TEM), 1x RIPA buffer supplemented with 10 μL/mL Halt™ Protease Inhibitor Cocktail (Thermo Fisher Scientific) for protein quantification, or the appropriate cell culture medium for functional assays. Samples were stored in Eppendorf® Protein LoBind tubes (Millipore Sigma). Fractions used for functional assays, NTA, TEM, and total protein were applied within 24 h following isolation, and fractions prepared for protein quantification (mass spectrometry and multiplex analyses) were stored at -80°C until analysis.

### 5.7 Nanoparticle tracking analysis

Particle size distribution and concentration were measured using a Nanosight Pro (Malvern Panalytical). EV-enriched fractions were diluted 50-fold in DPBS, and 0.5-1 mL of the diluted sample was loaded into a 1 mL syringe. Samples were introduced into the measurement chamber using a syringe pump at a flow rate of 3 μL/min. Measurements were acquired using a camera exposure of 16.8 ms and a contrast gain of 9. For each sample, five video captures of 750 frames were recorded. The measurement chamber was washed with 0.2 μm-filtered DPBS before and between samples.

### 5.8 Transmission electron microscopy

The morphology of EV-enriched fractions was examined using TEM. Samples were adsorbed onto formvar/carbon-coated 300-mesh copper grids (Electron Microscopy Sciences) for 10 min, washed with dH_2_O, and stained with 2% uranyl acetate. Grids were imaged using a Jeol JEM 1400 120 kV transmission electron microscope at an accelerating voltage of 80 kV.

### 5.9 Protein quantification

Total protein concentration in EV-enriched fractions was measured using a Pierce BCA Protein Assay Kit (Thermo Fisher Scientific) according to the manufacturer’s instructions. Briefly, 20 µL of sample or protein standard was mixed with 200 µL of working reagent and incubated at 37°C for 30 min. Absorbance was measured at 562 nm using a spectrophotometer (Infinite M200 Pro, Tecan).

The concentrations of select proteins associated with lysed EV fractions were assessed using a multiplex Human Exosome Characterization 8-Plex Assay (Eve Technologies, HEX-08-08) and Human Supplemental Biomarker 10-Plex Discovery Assay (Eve Technologies, HDHSB10). Samples were measured using a Bio-Plex 200 system. The exosome 8-plex assay measured the concentration of calreticulin, CD9, CD63, CD81, FLOT1, GAPDH, syntenin-1, and tumor susceptibility gene 101 (TSG101), and a fluorescence intensity of argonaute-2 (ago-2). The supplemental 10-plex assay measured the concentration of BDNF, CTSD, myeloperoxidase (MPO), NCAM, PAI-1, PDGF-AA, PDGF-AB/BB, RANTES, sICAM-1, and soluble vascular cell adhesion molecule-1 (sVCAM-1). Analytes below the assay’s limit of detection (CD9, FLOT1, syntenin-1, MPO, PDGF-AB/BB, and sVCAM-1) were not included in the analysis.

### 5.10 Mass spectrometry

For proteomic analysis, EV-enriched fractions were resuspended in DPBS at a 500-fold concentration relative to the starting sample volume and stored at -80°C until analysis. Samples were submitted to the UBC Proteomics Center for liquid chromatography-tandem mass spectrometry analysis. Prior to analysis, samples were reconstituted in 0.5% acetonitrile (ACN) and 0.1% formic acid (FA). Peptide concentration was estimated using a NanoDrop One spectrophotometer (Thermo Scientific) at 205nm, with baseline correction at 340nm. An equal quantity of peptides (100 ng) was injected for each sample.

Peptides were separated using a NanoElute 2 UHPLC system (Bruker Daltonics) coupled to a timsTOF Pro 2 mass spectrometer (TimsTOF Pro2; Bruker Daltonics). Chromatographic separation was performed using an Aurora Series Gen3 CSI column (25 cm x 75 μm, 1.7 μm particle size, 120 Å pore size; Ion Opticks) maintained at 50°C, with the autosampler maintained at 7°C. The mobile phases consisted of buffer A (0.1% FA and 0.5% ACN in water) and buffer B (0.1% FA and 0.5% water in ACN). Peptides were separated at a flow rate of 0.3 μL/min using the following gradient: 2-12% buffer B over 15 min, followed by 12–33% buffer B over 15 min, an increase to 95% buffer B over 0.5 min, and a 7.72 min hold at 95% buffer B.

Data-independent acquisition (DIA) was performed using parallel accumulation–serial fragmentation (PASEF) on the timsTOF Pro 2 mass spectrometer.

### 5.11 Proteomics data processing and analysis

Raw mass spectrometry data were processed using DIA-NN (version 1.8.1) [71] in library-free mode. Searches were performed against the UniProt *Homo sapiens* FASTA (reviewed sequences only) database, with common contaminants (211 entries). FASTA digest and deep learning-based spectra, RTs and IMs prediction were enabled using trypsin/P protease specificity and 1 missed cleavage. Other search parameters include N-terminal methionine excision and cysteine carbamidomethylation. Peptide length ranged from 7-30, precursor charge ranged 2-4, precursor m/z ranged 300-1200, and fragment ion m/z ranged 200-1800. Precursor false discovery rate was set to 1%, with 0 for settings ‘mass accuracy’, ‘MS1 accuracy’ and ‘scan window’. Settings ‘heuristic protein inference’, ‘use isotopologues’, ‘match between run’, and ‘no shared spectra’ were all enabled. Protein inference was performed at the gene level using the double-pass neural network approach and Robust LC high-precision settings. Cross-run normalization was disabled.

Protein abundance data were further processed in R (version 4.6.1). Data were filtered to remove non-human contaminants and any proteins identified in fewer than 2/3 samples for either group. Identified proteins were annotated against ExoCarta (version 6) and Vesiclepedia (version 5.1) databases to assess overlap with previously reported EV-associated proteins. Missing abundance values were imputed using the Perseus method, with a distribution width of 0.3 and a downshift of 1.8 standard deviations. Protein abundance values were log_2_-transformed, and differential protein abundance was assessed using limma [72]. GO enrichment analysis was performed using clusterProfiler [73], with biological process terms assessed against the background of all proteins detected in the dataset, and for all NSC and MSC proteins against the Vesiclepedia database at a qvalueCutoff of 0.05. Results were visualized using dotplot as part of the enrichplot package [74], and heat maps were generated for common contaminants and EV-specific proteins present in MSC- and NSC-EV fractions using ComplexHeatmap [75].

### 5.12 Derivation of BECs and treatments

hiPSCs were differentiated to BECs using a previously described protocol [76]. Briefly, passage 7 hiPSCs were seeded at 1.5 × 10^4^ cells/cm^2^ as single cells on Matrigel-coated six-well plates in Essential 8™ Medium (Thermo Fisher Scientific) supplemented with RevitaCell™ for the first 24 h. After 24 h, the medium was replaced with Essential 6™ Medium (Thermo Fisher Scientific) and subsequently changed daily for 3 days. On day 4, the medium was replaced with Human Endothelial Serum Free Medium (hESFM; Thermo Fisher Scientific) supplemented with B27 (Gibco), 20 ng/mL basic fibroblast growth factor (bFGF; Peprotech), and 10 μM retinoic acid (Millipore Sigma). On day 6, cells were dissociated using Accutase™ for 20 min and seeded onto collagen IV/fibronectin coated plates or transwell inserts in the same medium supplemented with Revitacell™. On day 7, the medium was replaced with hESFM supplemented with only B27. Barrier properties and endothelial marker expression were assessed on day 8.

For experiments, day 6 BECs were seeded at 2 x 10^5^ cells/cm^2^ in collagen IV/fibronectin-coated 48- or 96-well plates. After 24 h, cells were washed and the medium was replaced with fresh hESFM supplemented with B27. On day 8, cells received a half medium change of fresh medium, medium with LPS (5 μg/mL; eBioscience), or medium with LPS and either MSC- or NSC-EVs. EV-enriched fractions were added at a dose corresponding to the material isolated from 15 mL of CM per 1 mL of culture volume (15x concentration, equivalent to approximately 7.5 x 10^8^ particles/mL). Treatments were maintained for 24 h, after which culture supernatants were collected, and cells were tested or fixed for downstream analyses. BECs were tested immediately following differentiation to alleviate issues related to loss of phenotype over the culture period. The selected LPS concentration was chosen to mitigate any effects of differing cell proliferation between conditions, with MTT measurements indicating no significant differences in metabolic activity (Figure S4F).

### 5.13 Derivation of astrocytes and treatments

Astrocytes were differentiated from NSCs using a protocol from STEMCELL Technologies. Briefly, passage 1 NSCs were seeded at 2 x 10^5^ cells/cm^2^ onto Matrigel-coated six-well plates in NIM and maintained for 24 h. Cells were then switched to STEMdiff™ Astrocyte Differentiation Medium (ADM; STEMCELL Technologies), which was replaced daily for the first 6 days. Cells were subsequently passaged using Accutase and seeded at 1.5 x 10^5^ cells/cm^2^. ADM was replaced every 2-3 days over two passages, with differentiation continued for approximately 20-21 days. Cells were then passaged and seeded (1.5 x 10^5^ cells/cm^2^) in STEMdiff™ Astrocyte Maturation Medium (AMM), which was replaced every 2-3 days. Cells were passaged every 7 days and maintained in AMM for 21 days. Astrocyte identity was assessed by ICC for GFAP and GLAST.

For experiments, mature astrocytes were seeded into Matrigel-coated 48- or 96-well plates for experiments at 4.4 x 10^4^ cells/cm^2^ in AMM supplemented with Revitacell™. On day 1, the medium was replaced with fresh AMM. On day 4, cells received AMM alone, AMM with 250 nM Aβ42 oligomers (StressMarq), or AMM with 250 nM Aβ42 oligomers and EVs from either MSCs or NSCs. EV-enriched fractions were added at a dose corresponding to the material isolated from 15 mL of CM per 1 mL of culture volume. Treatments were maintained for 24 h before collection of culture supernatants and testing or fixation of cells for downstream analyses.

### 5.14 Transwell permeability assay

The permeability of BEC monolayers was assessed by measuring the transfer of fluorescein across Transwell inserts. On day 6 of differentiation, BECs were seeded on collagen IV/fibronectin-coated 24-well Transwell inserts (0.4 μm pore size, polyethylene terephthalate membrane, Corning) at a density of 1 x 10^6^ cells/cm^2^. Cells were added to the apical compartment in 200 μL of culture medium (hESFM supplemented with B27, bFGF, retinoic acid, and Revitacell™), with 900 μL of medium added to the basolateral compartment. On day 7, the inserts were washed twice with DPBS and the medium was replaced with hESFM supplemented with B27.

On day 8, sodium fluorescein was added to the apical compartment at a final concentration of 10 µM, prepared from a 10 mM stock solution diluted in medium. Inserts without cells were included as controls. Samples were collected from the basolateral compartment at 0, 15, 30, 45, 60, 90, and 120 min. At each time point, 50 μL was collected and replaced with an equal volume of fresh medium. Fluorescence was measured immediately after sampling at each time point on a spectrophotometer (Infinite M200 Pro, Tecan) at 460/515 nm excitation/emission.

### 5.15 Immunocytochemistry and image analysis

Cells were washed with DPBS and fixed with 4% PFA for 10 min at room temperature. Following 3 DPBS washes of 2 min each, cells were permeabilized with 0.1% Triton-X-100 (Millipore Sigma) for 10 min when required. Samples were blocked with 5% normal goat serum (NGS; Abcam) for 1 h at 4°C, washed, and incubated with primary antibodies diluted in 5% NGS overnight at 4°C. Cells were then washed and incubated with secondary antibodies for 1 h at room temperature. Nuclei were counterstained with DAPI (Thermo Fisher Scientific) for 5 min. Antibody information is provided in Table S2. Images were acquired using a Cytation 5 or 10 Cell Imaging Multimode Reader (Agilent BioTek) at 10x magnification. Image acquisition settings were kept consistent across samples within each experiment, and 5-9 images were taken per well. Image analysis was performed using ImageJ (version 1.54g). For BECs, mean fluorescent intensity (MFI) was quantified for the relevant endothelial markers and normalized to DAPI MFI. Background fluorescence was subtracted using control images acquired with the same imaging settings. For astrocytes, images were thresholded using the Huang method, and integrated density of each image was normalized to the number of DAPI-positive nuclei. Analyses were done per image, and then all images taken in the same well were averaged and compared as a single replicate.

### 5.16 Cytokine analysis

Cytokine quantification was performed on BEC supernatants using a multiplex Human Cytokine Proinflammatory Focused 15-Plex Discovery Assay (Eve Technologies, HDF15). This panel measured the concentration of granulocyte-macrophage colony-stimulating factor (GM-CSF), interferon-γ (IFNγ), IL-1β, IL-1 receptor antagonist (IL-1RA), IL-2, IL-4, IL-5, IL-6, IL-8, IL-10, IL-12p40, IL-12p70, IL-13, MCP-1, and TNF-α. Analytes below the limit of detection (GM-CSF, IFNγ, IL-1β, IL-1RA, IL-2, IL-4, IL-5, IL-6, IL-10, IL-12p40, IL-12p70, and IL-13) were excluded from the analysis.

### 5.17 Mitochondrial membrane potential

Mitochondrial membrane potential was assessed using the JC-1 - Mitochondrial Membrane Potential Assay Kit (Abcam), according to manufacturer protocols. Briefly, cells grown in clear-bottom black 96-well plates were washed with DPBS and incubated with 100 μL of 10 μM JC-1 working solution for 10 min in the dark. Cells were then washed twice and imaged in DPBS or fresh medium using a Cytation 5 imaging reader. JC-1 fluorescence was measured using the TRITC channel (excitation/emission: 535/590 nm) to detect JC-1 aggregates and the GFP channel (excitation/emission: 475/530 nm) to detect JC-1 monomers. Images were analyzed using ImageJ. Background fluorescence was subtracted using a rolling-ball background correction with a 50-pixel radius. The ratio of integrated density in the TRITC channel to that in the GFP channel was calculated as an indicator of mitochondrial membrane potential.

### 5.18 Oxidative stress

Intracellular oxidative stress was assessed using a DCFDA/H_2_DCFDA Cellular ROS Assay Kit (Abcam), according to manufacturer protocols. Briefly, cells in 96-well plates were washed and incubated with 100 μL of 10 μM working solution for 30 min. The dye solution was then replaced with fresh culture medium, and cells were incubated for a further 30 min. Fluorescence was imaged using the GFP channel on a Cytation 10 imaging reader. Images were analyzed using ImageJ, with background fluorescence corrected using a 50-pixel rolling ball radius. MFI was quantified following thresholding to assess intracellular DCF fluorescence.

### 5.19 Viability

Cell metabolic activity was assessed using the CyQUANT™ MTT Cell Proliferation Assay (Invitrogen, ThermoFisher), according to manufacturer protocols. Briefly, culture medium was removed from cells grown in a 96-well plate and replaced with 100 μL of fresh medium and 10 μL of 12 mM MTT stock solution per well. Plates were incubated for 4 h, after which 85 μL of medium was removed, and 50 μL of DMSO was added to dissolve the formazan crystals. Plates were mixed and incubated for 10 min, and absorbance was read at 540 nm on a spectrophotometer (Infinite M200 Pro, Tecan).

Cytotoxicity was assessed by measuring lactate dehydrogenase (LDH) released into culture supernatants using a CyQUANT™ LDH Cytotoxicity Assay (Invitrogen, ThermoFisher). Briefly, 50 μL of culture supernatant was transferred to a 96-well plate and mixed with 50 μL of reaction mixture. Samples were incubated for 30 min at room temperature in the dark, followed by the addition of 50 μL of stop solution. Absorbance was measured at 490 nm and at 680 nm. Background absorbance at 680 nm was subtracted from signal measured at 490 nm.

### 5.20 Statistical analysis

Data are presented as mean ± standard deviation. Statistical analyses were performed using GraphPad Prism (version 6). Differences between experimental groups were assessed using one-way analysis of variance (ANOVA), followed by Tukey’s multiple-comparisons test. Statistical significance was defined as p < 0.05. Unless otherwise indicated, experiments included at least three independent biological replicates representing individual wells/flasks.

## Author contributions

J.P. Conceptualization, investigation, writing – original draft, methodology, validation, visualization, writing – review and editing. F.K. Investigation, methodology. A.O. Investigation, methodology, writing – review and editing. K.S.E. Writing – review and editing, supervision. S.M.W. Writing – review and editing, supervision, resources, funding acquisition.

## Acknowledgements

The authors are grateful for support from Megan Parmer who contributed to experiment preparation, and Mohammadparsa Khakpour who helped with imaging chondrogenic pellet sections.

## Funding

This work was supported by a Discovery Grant from the Natural Sciences and Engineering Research Council (NSERC) of Canada to S.M.W. (RGPIN-2017-04044), the Canadian Institutes of Health Research Project Grant to S.M.W. (project grant 460840), a Post-Doctoral award from the Alzheimer Society Research Program to J.P. (0000000106), and a Michael Smith Health Research B.C./Canadians for Leading Edge Alzheimer Research Trainee Grant to A.O. (RT-2023-3070).

## Conflicts of Interest

S.M.W. is the CEO of Axolotl Biosciences which develops novel bioinks and is unrelated to the current work. All other authors have no conflicts of interest to disclose.

## Data Availability Statement

All data are available in the main text, cited online repositories, or the supplementary materials.

