## Supplemental Material for "Comparing neural and mesenchymal stem cell-derived extracellular vesicles as a cell-free therapy for Alzheimer’s disease"

* Corresponding author
### Equal contributions

* Correspondence to J. Phelps:
Department of Mechanical Engineering
University of Victoria
jphelps@uvic.ca
ORCID: 0000-0002-4834-1547

***Table S1**. Antibodies used to determine surface marker expression of MSCs using flow cytometry (all manufactured by eBioscience, purchased from Thermo Fisher Scientific)*

| *Antibody* | *Clone* | *Conjugation* | *Catalogue Number* |
| --- | --- | --- | --- |
| CD105 (Endoglin) Mouse anti-Human | SN6 | IgG1 PE | 12-1057-41 |
| CD73 Mouse anti-Human | AD2 | IgG1 FITC | 11-0739-41 |
| CD90 (Thy1) Mouse anti-Human | 5E10 | IgG1 FITC | 11-0909-41 |
| CD45 Mouse anti-Human | HI30 | IgG1 FITC | 11-0459-41 |
| CD34 Mouse anti-Human | FH11 | IgG1 FITC | 11-0349-41 |
| CD14 Mouse anti-Human | C1D3 | IgG1 FITC | 11-0149-41 |
| HLA-DR Mouse anti-Human | LN3 | IgG2b FITC | 11-9956-41 |
| CD19 Mouse anti-Human | HIB19 | IgG1 FITC | 11-0199-41 |
| Isotype control - Mouse | P3.6.2.8.1 | IgG1 PE | 12-4714-41 |
| Isotype control - Mouse | P3.6.2.8.1 | IgG1 FITC | 11-4714-41 |
| Isotype control - Mouse | eBMG2b | IgG2b FITC | 11-4732-41 |

***Table S2**. Antibodies used for immunocytochemistry of NSCs, BECs, and astrocytes*

| *Antibody - Host* | *Clone* | *Dilution* | *Catalogue Number* | *Manufacturer (Distributor)* | *Permeabilized* |
| --- | --- | --- | --- | --- | --- |
| SOX2 - Mouse IgG1 | 20G5 | 1:200 | MA1-014 | Invitrogen (Thermo Fisher Scientific) | Yes |
| Nestin - Rabbit IgG | | 1:100 | PA5-82905 | Invitrogen (Thermo Fisher Scientific) | Yes |
| PAX6 - Mouse IgG1 | 13B10-1A10 | 1:100 | MA1-109 | Invitrogen (Thermo Fisher Scientific) | Yes |
| ZO-1 - Rabbit IgG | | 1:100 | 40-2200 | Invitrogen (Thermo Fisher Scientific) | No |
| GLUT-1 - Mouse IgG2b | 2476 | 1:100 | 6513-MSM5-P1 | NeoBiotechnologies (Thermo Fisher Scientific) | No |
| Claudin-5 - Rabbit IgG | | 1:100 | 34-1600 | Invitrogen (Thermo Fisher Scientific) | No |
| Occludin - Mouse IgG1 | OC-3F10 | 1:200 | 33-1500 | Invitrogen (Thermo Fisher Scientific) | No |
| GFAP - Rabbit IgG | EPR1034Y | 1:500 | ab68428 | Abcam | Yes |
| GFAP - Mouse IgG1 | 5C10 | 1:1000 | ab190288 | Abcam | Yes |
| GLAST - Rabbit IgG | | 1:250 | PA5-72895 | Invitrogen (Thermo Fisher Scientific) | Yes |
| DNA/RNA damage – Mouse IgG2b | | 1:1000 | SMC-155 | StressMarq Biosciences | Yes |
| Aβ1-42 oligomer – Rabbit IgG | | 1:500 | SMC-619 | StressMarq Biosciences | Yes |
| P-tau (Ser202, Thr205) – Mouse IgG1 | AT8 | 1:500 | MN1020 | Invitrogen (Thermo Fisher Scientific) | Yes |
| Goat anti- Mouse IgG Alexa Fluor™ 488 | | 1:400 | A-11029 | Invitrogen (Thermo Fisher Scientific) | n/a |
| Goat anti-Rabbit IgG Alexa Fluor™ 568 | | 1:1000 | A-11011 | Invitrogen (Thermo Fisher Scientific) | n/a |

***Table S3**. Number of proteins found in MSC- and NSC-derived EVs overlapping with those listed in ExoCarta and Vesiclepedia online databases*

| | *Total* | *Both databases* | *ExoCarta only* | *Vesiclepedia only* | *Neither* | *ExoCarta Top 100* |
| --- | --- | --- | --- | --- | --- | --- |
| All | 760 | 692 | 9 | 33 | 26 | 83 |
| MSC-EVs | 732 | 675 | 9 | 24 | 24 | 83 |
| NSC-EVs | 313 | 287 | 0 | 14 | 12 | 55 |

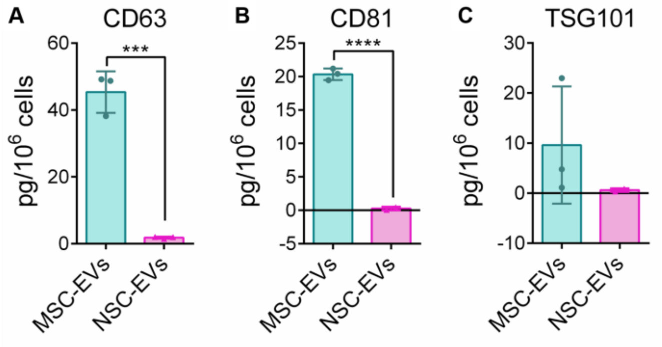


***Figure S1.*** *Concentration of CD63 (**A**) CD81 (**B**), and TSG101 (**C**) in pg per approximately one million secreting cells in EV fractions.*

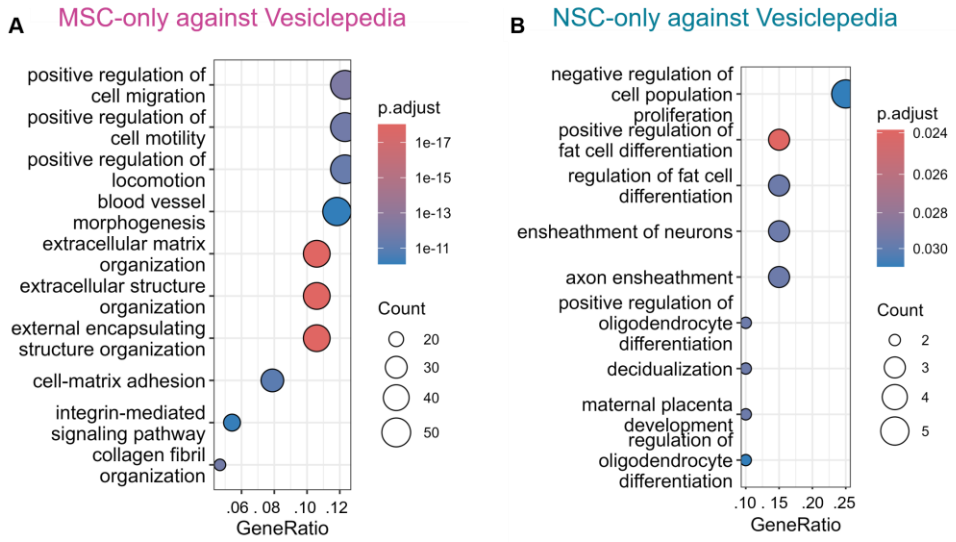


***Figure S2.*** *Gene ontology analysis of MSC- (**A**) and NSC-EV (**B**) fractions enriched against the Vesiclepedia database.*

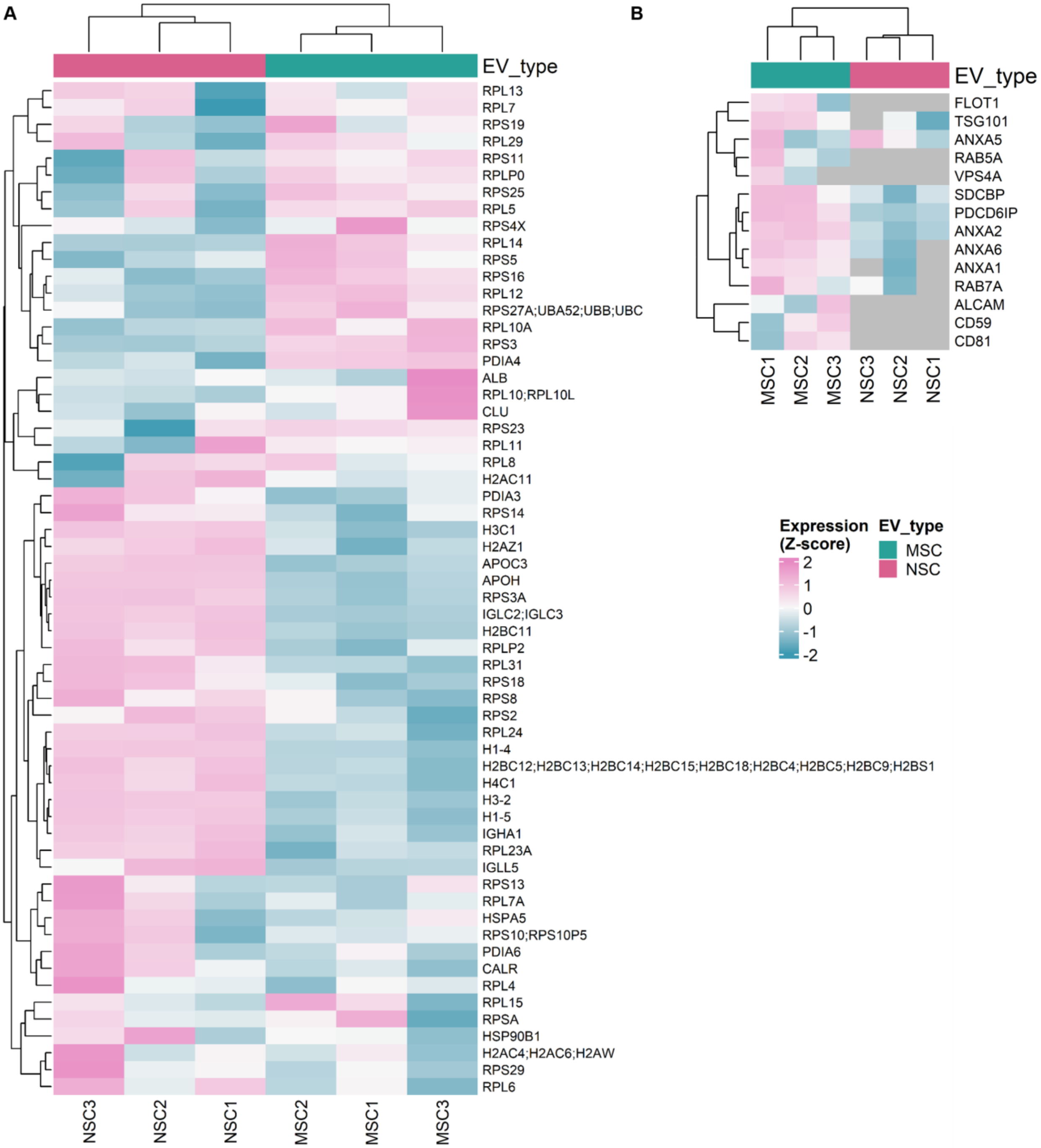


***Figure S3.*** *Heat map of enriched common contaminants (**A**) and EV proteins (**B**) in MSC- and NSC-EV fractions.*

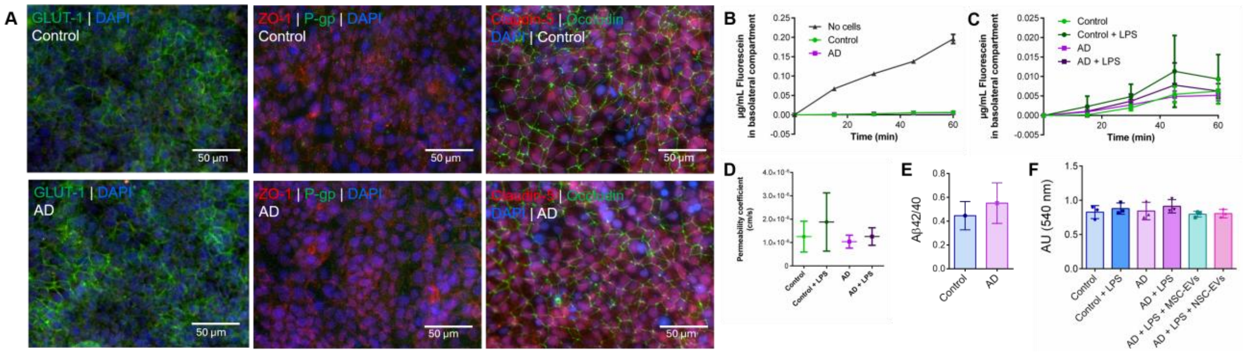


***Figure S4.** ICC images of control and PSEN2 (AD) BECs showing positive staining for GLUT-1, ZO-1, P-gp, Claudin-5, Occludin, and DAPI (**A**). Fluorescein was measured in the basolateral compartment of transwells with BECs seeded in the apical compartment over 60 min, showing comparison to a no cell control (**B**), both cell lines with and without LPS (**C**), and the measured permeability coefficients (**D**). Aβ42/40 ratio was measured using ELISA in control and AD cell supernatant (**E**). An MTT assay showed similar metabolic activity for both control and AD BECs with and without LPS and EVs (**F**). Bar and line graphs represent mean ± standard deviation.*

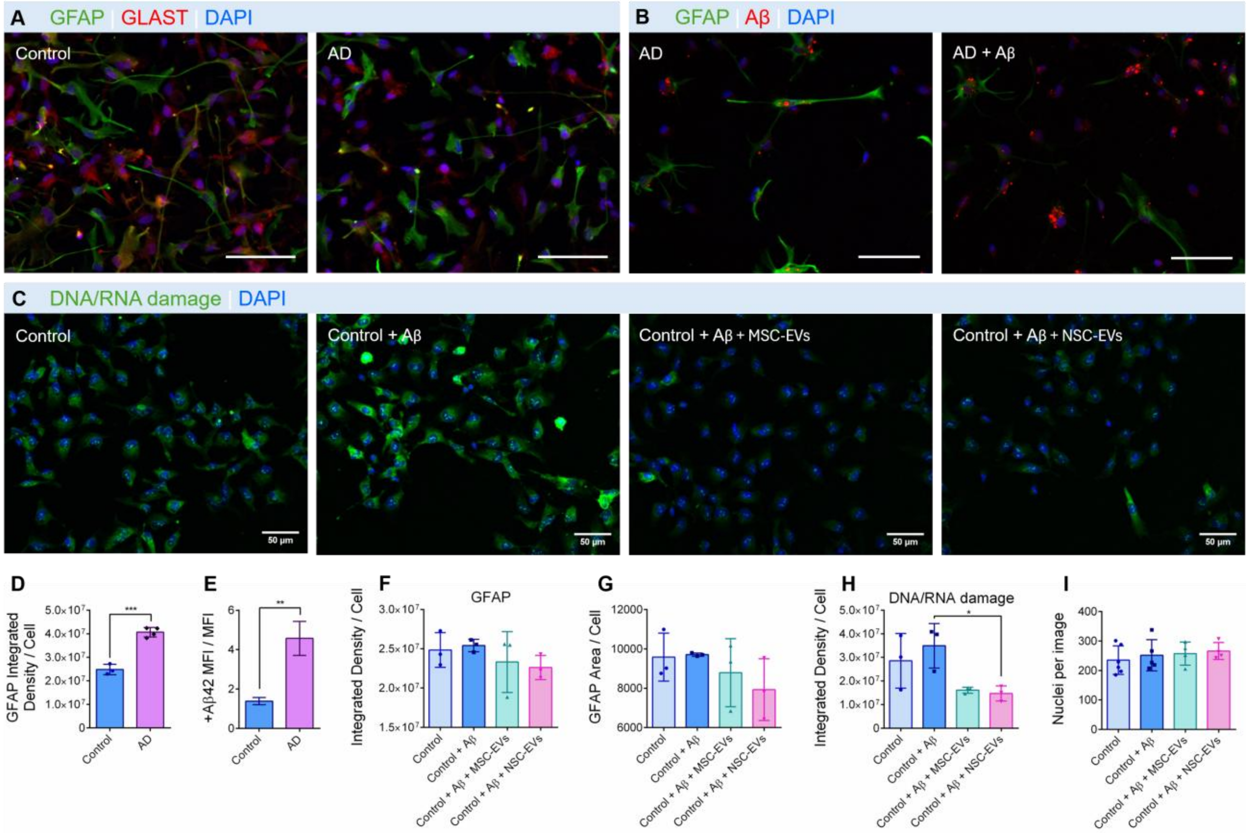


***Figure S5.*** *Effect of MSC- and NSC-EVs on Aβ-challenged iPSC-derived astrocytes. ICC images of control and AD astrocytes staining for GFAP and GLAST (**A**). ICC images of AD astrocytes with and without the addition of Aβ42 oligomers stained for GFAP and Aβ42 oligomers (**B**). ICC images of isogenic control astrocytes stained for DNA/RNA damage challenged with Aβ42 oligomers for 24 h with and without MSC- and NSC-EVs (**C**). Differences between GFAP integrated density per cell comparing control and AD astrocytes (**D**). Ratio of Aβ42 staining in cells challenged with Aβ42 to those without challenge in controls compared to PSEN2 (AD) astrocytes (**E**). Differences between conditions were quantified by integrated density per cell for GFAP (n=3) (**F**), GFAP area per cell (n=3) (**G**), integrated density per cell for DNA/RNA damage (n=3) (**H**), nuclei per image as a measure of cell density (**I**). Scale bars represent 50 µm. Bar graphs represent mean ± standard deviation.* * $p < 0.05$, ** $p < 0.01$, *** $p < 0.001$.
